# Molecular signatures of insecticide resistance in *Anopheles albimanus* populations across Central America, a target for malaria elimination

**DOI:** 10.64898/2026.12.22.776099

**Authors:** Juan C Lol, Jana Sophia Rubel, Luisa Moreno Bußhoff, Denis Escobar, David Soto, Jose R Loaiza, Sara O’Malley, Mark M Janko, William K Pan, Norma Padilla, Victoria A Ingham

**Affiliations:** Center for Integrated Infectious Diseases, Heidelberg University, Medical Faculty, Heidelberg, 69120, Germany; Instituto de Investigaciones en Microbiología, Facultad de Ciencias, Universidad Nacional Autónoma de Honduras (UNAH), Tegucigalpa, Honduras; Ministerio de Salud de Nicaragua (MINSA), Managua, Nicaragua; Instituto de Investigaciones Científicas y Servicios de Alta Tecnología (INDICASAT) de Panamá, Panama City, Panama; Nicholas School of Environment, Duke University, Durham, NC, USA; Department of Epidemiology and Environmental Health, University at Buffalo, Buffalo, NY, USA; Duke Global Health Institute, Duke University, Durham, NC, USA; Centro de Estudios en Salud, Universidad del Valle de Guatemala, Guatemala City, Guatemala; German Center for Infection Research (DZIF), Partner site Heidelberg, Heidelberg, Germany; Vector Biology Department, Liverpool School of Tropical Medicine, Pembroke Place, Liverpool, L3 5QA, UK

**Keywords:** *Anopheles albimanus*, pyrethroids, *kdr* mutation, *rdl* mutation, Central America, malaria

## Abstract

Malaria remains one of the deadliest diseases in tropical and sub-tropical regions with insecticide-based interventions representing the most efficacious way to prevent malaria transmission; however, long-term use of insecticides imposed a strong selection pressure on *Anopheles* mosquito populations, resulting in the emergence of insecticide resistance. The intensity of insecticide resistance, and the mechanisms involved are widely described in the *Anopheles gambiae* complex from the African continent. In contrast, insecticide resistance in *Anopheles albimanus*, a major malaria vector in the Americas, has been poorly characterized. We developed a novel TaqMan assay for L995F and L995C knockdown resistance (*kdr*) genotyping and applied it, alongside Sanger sequencing of the GABA receptor gene *rdl*, to wild-caught *An. albimanus* collected across Central America during 2022-2025. Both L995F and L995C *kdr* mutations were detected. These mutations were widespread in Panama and Honduras, whilst 995F was detected in Nicaragua and 995C in Guatemala at low frequency. The *rdl* mutations A302S and V333I were detected across three sites in Panama. A302S was also found at high frequency in Honduras, at very low frequency in Nicaragua, and was absent from Guatemala. These findings demonstrate marked spatial and temporal heterogeneity in target-site resistance across Central America and establish a baseline for regional surveillance. Phenotypic monitoring and whole-genome sequencing are needed to assess the operational consequences of these mutations and resolve their spread and evolution in *An. albimanus*.

## Introduction

Malaria remains one of the world’s deadliest diseases, causing approximately 287 million cases and 634 000 deaths globally in 2025^1,2^. Malaria is caused by *Plasmodium* parasites which are transmitted by the bite of female mosquitoes from the *Anopheles* genus^3^. Malaria cases have declined substantially in many countries in the last decade. Central America in particular has made notable progress towards malaria control and elimination, with Belize and El Salvador certified malaria free in 2021^4^ and in 2023^5^, respectively. Further, a reduction of more than 50% in malaria cases was observed between 2015 and 2025 in Guatemala and Honduras^2^; however, a resurgence of malaria was documented in Nicaragua, Costa Rica and Panama in the same period, threatening the 2030 elimination goal in the Central American region^2^. Of the 20 994 confirmed cases in Central America in 2024, 95.4% were caused by *Plasmodium vivax*, with all cases in Guatemala attributed to this species^1^. In 2025, *Plasmodium falciparum* was reported only in Nicaragua (11.4%), Costa Rica (47.8%) and Panama (0.1%), and between 2015 and 2025, reported *P. falciparum* cases declined by 100% in Honduras^2^.

Although several *Anopheles* contribute to malaria transmission in Latin America, *Anopheles darlingi* is a major malaria vector in South America, while *Anopheles albimanus* is a dominant vector across Central America, reflecting its widespread distribution and ecological plasticity^6-11^. Both species belong to the subgenus *Nyssorhynchus* and are evolutionary distinct from the *Anopheles gambiae* complex, with genome sequencing studies indicating that these lineages diverged approximately 100 million years ago^12^. Nevertheless, research on malaria vectors is focused on sub-Saharan Africa, a focus of intense malaria transmission^13,14^ and insecticide resistance^15^. Based on these differences, research in *An. albimanus* is essential to understand the evolution of mosquito traits (insecticide resistance, behaviour or vector competence) that could increase malaria transmission. Then, *An. albimanus* is distributed from the southern region of Mexico to the northern region of Colombia^16^ and exhibits different sexual traits^17^, resting behaviour and host preferences^18^ compared to the major African malaria vectors *An. funestus*^19,20^ and *An. gambiae* s.l.^21,22^. It also differs from the degree of anthropophilic^23-26^ and flexible endophilic behaviour^16,26,27^ observed in *An. darlingi*. Previous studies in *An. albimanus* provided evidence of a panmictic population across Central America, suggesting high levels of gene flow despite country-specific selection pressures^8,28-30^. Malaria control in Central America relies on prompt malaria diagnosis and treatment, as well as vector interventions like insecticide-treated nets (ITNs) with pyrethroids^31^. Long-term use of insecticides imposes a selection pressure and leads to the emergence of insecticide resistance, as observed in African mosquitoes^32^. Limited infrastructure, trained personnel and funding have hindered continuous monitoring of insecticide resistance in Central America, but sporadic reports have confirmed the emergence of pyrethroid resistance in *An. albimanus*^33,34^.

Insecticide resistance in mosquitoes can be mediated by a complex combination of mechanisms such as target-site mutations, enhanced detoxification rate of insecticides by metabolic enzymes, sequestration of insecticides by chemosensory proteins, thickening of mosquito cuticle or changes in the microbiome^35^. In the case of *An. albimanus*, insecticide resistance mechanisms have been poorly described compared with those in African malaria vectors. One of the best described pyrethroid resistance mechanisms in *Anopheles* mosquitoes is knock-down resistance (*kdr*) ^36^. *Kdr* refers to non-synonymous mutations in the voltage-gated sodium channel (*VGSC*) gene, the target site of pyrethroids and DDT in the nervous system of mosquitoes. Three different *kdr* mutations at position 995 have been described in *Anopheles* mosquitoes, with L995F and L995S reported in Africa^36,37^ and L995F and L995C in Asia^38,39^ and America^40^. Amongst these *kdr* mutations, functional validation showed that the L995F mutation confers resistance against DDT and pyrethroids in *An. gambiae* in the absence of other resistance mechanisms^41^. In *An. albimanus*, screening of historical samples from the Americas identified the *kdr* mutations L995F and L995C for the first time in samples collected during the 1990s^40^. More recently, other studies reported populations of *An. albimanus* carrying *kdr* mutations in Panama^42^, Ecuador^43^ and Peru^44^. In addition to *kdr*-mediated resistance, a mutation at codon 302 in the gene encoding a subunit of the insect gamma-aminobutyric acid (GABA) receptor, result in an alanine to serine substitution (A302S) which confers resistance to dieldrin^45^. A recent study demonstrated that the GABA-receptor acts as a secondary target for pyrethroid insecticides^46^, suggesting that previously reported mutations in this gene may contribute to pyrethroid resistance. The A302S substitution is commonly known as the resistance-to-dieldrin (*rdl*) mutation and has been reported in *An. albimanus* from Panama^42^, Guatemala^44^ and Peru^44^. Thus, the presence of *kdr* and *rdl* mutations in wild-caught mosquito populations can be used as a proxy to monitor insecticide resistance.

In this study, we designed and applied a novel TaqMan assay to genotype the L995F and L995C *kdr* mutations in wild-caught *An. albimanus* collected across Central America between 2022 and 2025. Together with Sanger sequencing of *rdl*, this enabled the first regional molecular screening of target-site mutations associated with insecticide resistance and provided an updated assessment of their distribution in the context of malaria elimination.

## Methods

### Study design, mosquito samples and study sites

A descriptive cross-sectional entomological study was conducted for the screening of *kdr* and *rdl* mutations in wild-caught female *An. albimanus* from different sites across Central America (**Figure 1; Supplementary Table 1**). These entomological samples were provided by our collaborators from Guatemala, Honduras, Nicaragua, and Panama, and all mosquitoes were previously collected in collaboration with the public health entomologists of each country as part of the entomological surveillance. Different collection methods were used, such as resting collections in cattle sheds and outdoor collections during the night^47^. Each mosquito was classified as *An. albimanus* based on its morphological features following the illustrated key for mosquitoes of Central America and Mexico^48^.

**Table 1.**
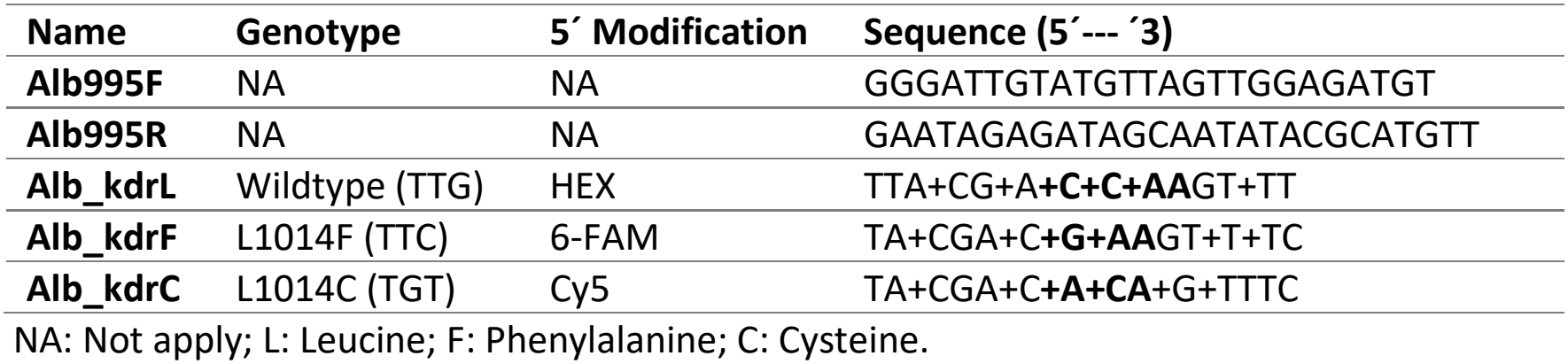
List of primers and probes used in the TaqMan assay for the molecular screening of *kdr* mutations in *An. albimanus*. “+” indicates the base is a LNA nucleotide.

**Figure 1.**
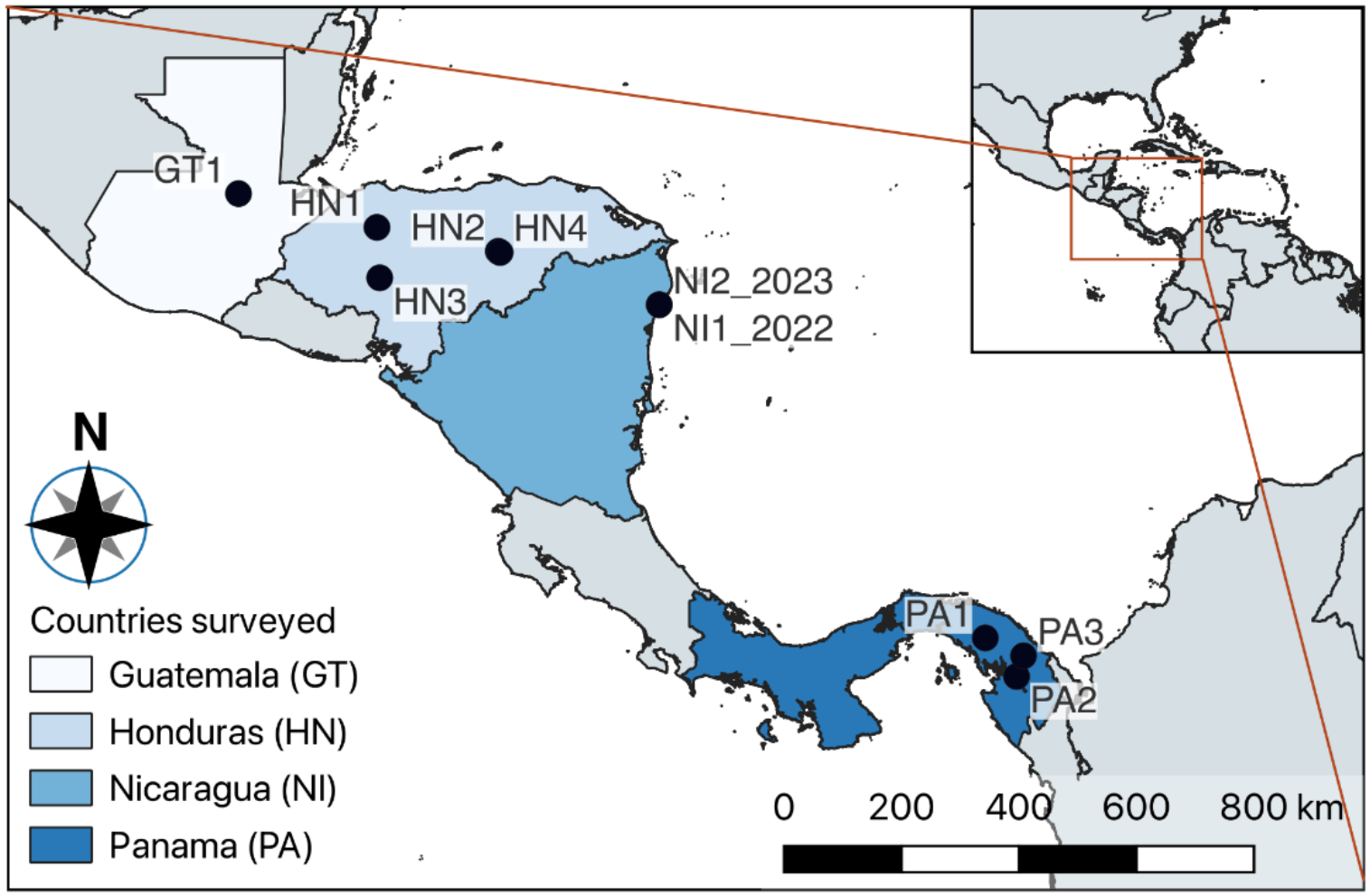
Map of the mosquito collection sites across Central America for *An. albimanus*. GT1: Aldea Chajmaic, Guatemala (collected in 2023); HN1: Santa Rita, Honduras (collected between 2024-2025); HN2: Catacamas 1, Honduras (collected between 2024-2025); HN3: Comayagua, Honduras (collected between 2024-2025); HN4: Catacamas 2, Honduras (collected between 2024-2025); NI1_2022: Barrio Aleman, Nicaragua (collected in 2022); NI2_2023: Barrio Aleman, Nicaragua (collected in 2023); PA1: Tortí, Panama (collected in 2023); PA2: Matusagaratí, Panama (collected in 2023); PA3: Cannán-Membrillo, Panama (collected in 2024). Map was developed using publicly available administrative boundaries by QGIS 3.34.

Each study site was selected based on its malaria transmission risk (active, residual or cleared foci), vector control measures, agricultural activity, and record of insecticide resistance. In Guatemala, mosquitoes were collected in Aldea Chajmaic (GT1) and this site is located in the municipality of Fray Bartolomé de las Casas. This municipality is characterized by different active and residual foci for malaria transmission and 97 malaria cases were reported for this site in 2024^49^. This area was characterized by subsistence farming, but emerging and intensive agricultural activity by African palm oil has been observed in the last decade^50^; however, previous results confirmed that *An. albimanus* from Aldea Chajmaic in Guatemala was fully susceptible to 12.5 μg /mL deltamethrin by the CDC bottle bioassay^51^ between 2012 and 2017 (unpublished results, Norma Padilla). In Honduras, mosquitoes were collected in Santa Rita (HN1), department of Yoro (with residual foci), two sites in Catacamas (HN2 and HN4), department of Olancho (with active foci), and in Comayagua (HN3), department of Comayagua (with cleared foci)^52^. Insecticide resistance was documented in these mosquito populations by the CDC bottle bioassay^51^ against 12.5 μg/mL deltamethrin and 21.5 μg/mL permethrin (unpublished results, Denis Escobar). In Nicaragua, mosquitoes were collected in January, 2022 (NI1_2022) and July, 2023 (NI_2023) from Barrio Aleman which is located in the municipality of Puerto Cabezas and agricultural activity is not common in this site. This municipality accounts for approximately 90% of malaria cases reported in Nicaragua in the last years (Ministry of Health, Nicaragua)^53^. In 2022, insecticide resistance against 0.05% deltamethrin and 0.5% etofenprox by the WHO tube test was reported for *An. albimanus* from Barrio Aleman, Puerto Cabezas^54^. In Panama, mosquito populations were not tested for insecticide resistance. Females of *An. albimanus* were collected across three sites with historical malaria transmission: Tortí (PA1), Matusagaratí (PA2), and Canaán-Membrillo (PA3). Among these, only Canaán-Membrillo, located in the Darien province, remains as an active focus for malaria transmission, a status likely associated with massive irregular human migration flows^55,56^.

### Mosquito DNA isolation

Genomic DNA (gDNA) was isolated from mosquitoes of Nicaragua collected in 2022 using 100 µL of DNAzol (Invitrogen) as previously described^57^. For the remaining samples, DNA extraction was performed using the DNAeasy Blood & Tissue Kit (QIAGEN) according to the manufacturer’s instructions with a final elution volume of 30 μL. All samples were quantified by NanoDrop (ThermoFisher Scientific) and stored at -20°C.

### *Kdr* screening

A novel TaqMan probe-based qPCR assay was developed to screen two *kdr* mutations (pyrethroid-resistance associated mutations) in *An. albimanus* using a new approach to improve specificity^58^. The target *kdr* mutations were the L995F (TTG/TTC) and L995C (TTG/TGT), which are the only mutations reported previously in *An. albimanus*^40^. Thus, a forward and reverse primer and three Affinity Plus™ qPCR probes (**Table 1**) were designed with the support of the IDT EMEA Scientific Applications Support. The assay was optimised to detect the three different alleles in one reaction and each reaction was set up in a final volume of 10 μL containing 3.3 μL of molecular grade H_2_O, 5 μL of PrimeTime One-Step RT-qPCR Master Mix (IDT), 0.2 μL of each primer (10 mM), 0.1 μL of each probe (10 mM) and 1 μL of gDNA (≥ 10 ng/μL). TaqMan assay was performed on a CFX96™ Real-Time System (Bio-Rad) using the following cycling conditions: 3 min at 95°C, and 40 cycles of 10 s at 95°C and 30 s at 55°C. Results were analysed using C1000 Touch™ Thermal Cycler with CFX Maestro 4.1 software (Bio-Rad) and the Cq threshold was set to 32. To eliminate background fluorescence, relative fluorescence unit (RFU) thresholds of 200, 300, and 400 were used for HEX (wild-type allele), FAM (L1014F allele), and Cy5 probes (L1014C allele), respectively. Each run included positive controls (confirmed by sequencing) for the genotypes TTG/TTG (L/L), TTC/TTG (F/L), TTC/TTC (F/F), TTC/TGT (F/C), and TGT/TGT (C/C) as well as H_2_O as a negative control.

Nicaraguan samples collected in 2022 (before the development of this TaqMan assay) and samples showing a negative result in the TaqMan assay were processed by a conventional PCR and Sanger sequencing. For this, a partial fragment of 284 bp spanning the *kdr* mutation for each mosquito was amplified using the primer AAKDRF2^40^ and AADKDRR2^57^. The PCR reaction contained 1X Colorless GoTaq Flexi Buffer (Promega), 1.5 mM MgCl2 (Promega), 0.2 mM dNTPs (Promega), 2.5 μM of each primer, 1.25 U of GoTaq Hot Start Polymerase (Promega), and 2 μL of gDNA (diluted at 2.5 ng/μL) in a final volume of 50 μL. The amplification conditions included an initial denaturation at 95 °C for 3 min, followed by 40 cycles at 95 °C for 45 s, 47 °C for 45 s, and 72 °C for 1 min, with a final extension step of 5 min at 72 °C. The PCR reactions were performed in a Biometra TOne PCR Thermocycler (Analytik Jena) and PCR products were visualized on a 1.5% agarose gel stained with peqGREEN RNA/DNA Dye (Peqlab) under UV light. Positive samples were purified using the QIAquick PCR Purification Kit (Qiagen) and sent to Azenta (Germany) for sequencing using both PCR primers. Electropherograms were visualized and edited using FinchTV (Geospiza, Inc) and *kdr* mutations were identified against the susceptible reference sequence of *An. albimanus* (VectorBase ID: AALB20_033285).

### *Rdl* screening

A partial fragment of 507 bp of the subunit of the *GABA*-receptor gene was amplified in a sub-sample for each study site using the published primers Fwd1 and Rev2^42^. The PCR reaction contained 1X Phusion High-Fidelity PCR Master Mix (ThermoFisher Scientific), 0.5 μM of each primer, and 2μL of gDNA in a final volume of 50 μL. The amplification was performed in a Biometra TOne PCR Thermocycler (Analytik Jena) using the following cycling conditions: an initial denaturation at 94 °C for 3 min, followed by 35 cycles at 95 °C for 30 s, 50.5 °C for 30 s, and 72 °C for 1 min, with a final extension step of 5 min at 72 °C. PCR products were visualized on a 1.5% agarose gel stained with peqGREEN RNA/DNA Dye (Peqlab) under UV light. Positive samples were purified using the QIAquick PCR Purification Kit (Qiagen) and sent to Azenta (Germany) for sequencing using the forward primer. Electropherograms were visualized and edited using FinchTV (Geospiza, Inc) and mutations in the *rdl* region were identified against the susceptible reference sequence of *An. albimanus* (VectorBase ID: AALB20_031560).

## Results

### Development of a TaqMan assay reveals the widespread distribution of *kdr* mutations L995F and L995C in *An. albimanus*

To facilitate large-scale screening of insecticide resistance-associated mutations in *An. albimanus*, we developed and optimized a novel TaqMan assay targeting the two *kdr* mutations, L995F and L995C. Assay performance was validated against Sanger sequencing in a subset of 30 mosquitoes from Guatemala (n = 3), Nicaragua (n = 13) and Panama (n = 14), demonstrating an overall concordance of 93% (28/30 individuals). We subsequently applied the assay to 264 wild-caught female *An. albimanus* collected across four Central American countries: Guatemala (n = 44), Honduras (n = 92), Nicaragua (n = 51) and Panama (n = 77), enabling us to investigate the geographical distribution of these mutations across the region. Both L995F and L995C were detected across the Central American region, with at least one mosquito carrying either mutation identified at every study site (Figure 2). Different geographic patterns were observed for the *kdr* mutations. The L995F mutation was found in Honduras, Nicaragua and Panama whereas the L995C mutation was observed in Guatemala, Honduras and Panama. Approximately 6.8% of the mosquitoes screened in Guatemala were carrying the heterozygous L995C mutation (L/C) and the remaining samples showed the wild-type allele (L/L). In contrast, only two sites out of four in Honduras (HN1 and HN4) showed the homozygous wild-type allele (L/L) with a frequency between 15.2% and 21.4%. Furthermore, multiple *kdr* genotypes were detected at all sites in Honduras, with homozygous L995F (F/F) and compound heterozygous L995F/L995C (F/C) being the most frequent. In Nicaragua in 2022, around 83.3% of the mosquitoes were carrying the homozygous L995F genotype (F/F) but a drastic decline in the frequency of this mutation was observed in 2023, here no mosquitoes were homozygous L995F (F/F), and only 18.2% were heterozygous (L/F). In Panama, mosquitoes carrying *kdr* mutations were detected at all sites, predominantly as L995F homozygous (F/F) with frequencies ranging from 50% to 90%. The homozygous wild-type genotype (L/L) was only detected in two sites (PA2 and PA3) at frequencies from 3.7% to 6.7%. Notably, mosquitoes carrying double mutants (F/C) were only observed in PA2 and PA3, but at all the sites in Honduras, with frequencies ranging from 6.1% to 50%.

**Figure 2.**
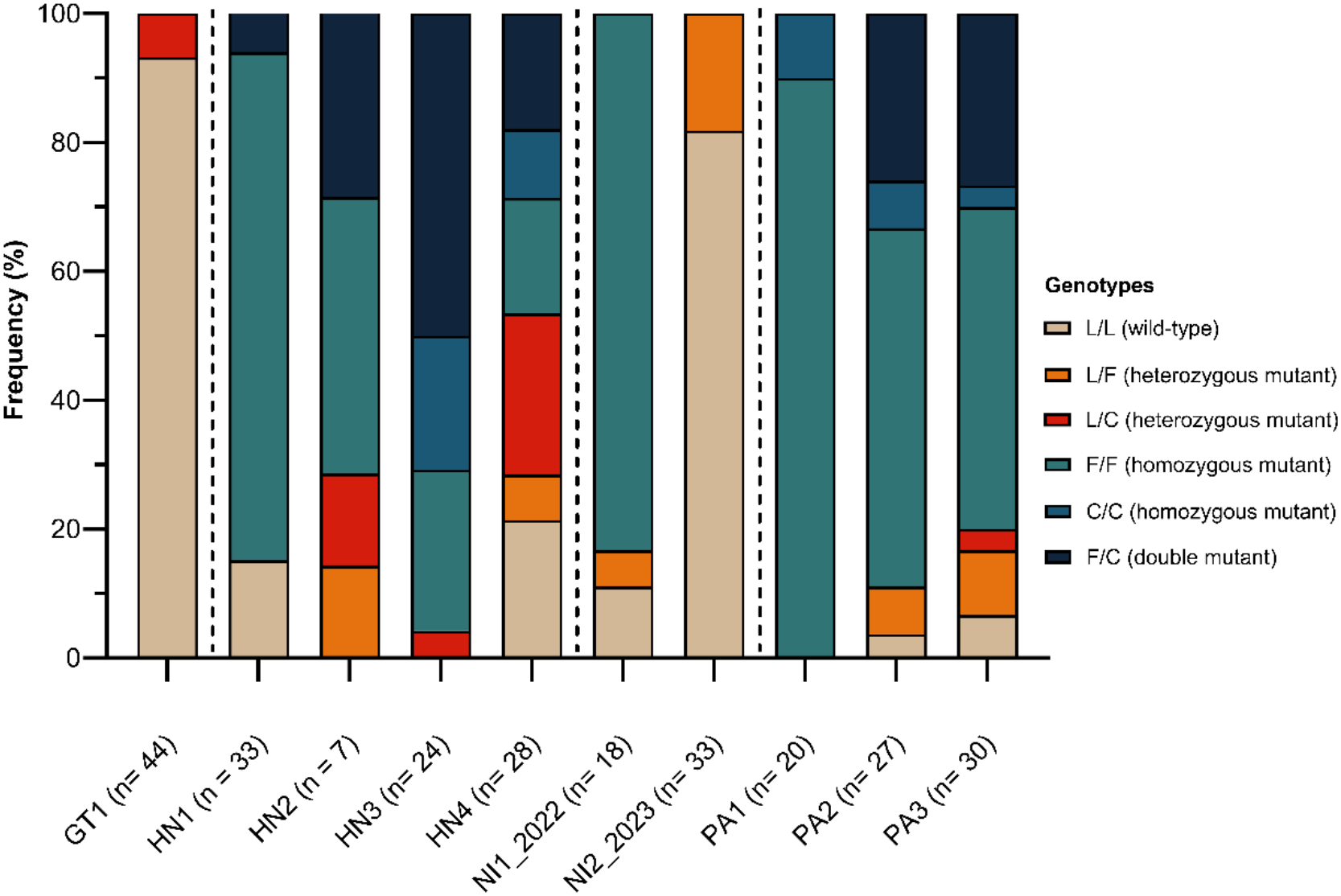
Genotype frequencies of *kdr* mutations L995F/C in *An. albimanus* populations across Central America between 2022 and 2025. GT1: Aldea Chajmaic, Guatemala (collected in 2023); HN1: Santa Rita, Honduras (collected between 2024-2025); HN2: Catacamas 1, Honduras (collected between 2024-2025); HN3: Comayagua, Honduras (collected between 2024-2025); HN4: Catacamas 2, Honduras (collected between 2024-2025); NI1_2022: Barrio Aleman, Nicaragua (collected in 2022); NI2_2023: Barrio Aleman, Nicaragua (collected in 2023); PA1: Tortí, Panama (collected in 2023); PA2: Matusagaratí, Panama (collected in 2023); PA3: Cannán-Membrillo, Panama (collected in 2024); n: Sample size; L: Leucine; F: Phenylalanine; C: Cysteine.

### Contrasting spread patterns of *rdl* mutations A302S and V333I in *An. albimanus*

A total of 191 wild-caught mosquitoes were screened for the presence of *rdl* mutations (34 individuals from Guatemala, 88 individuals from Honduras, 15 individuals from Nicaragua, and 54 individuals from Panama). Our molecular screening confirmed the presence of mutations A302S and V333I in the Central American region (**Figure 3**). The A302S, which is associated with dieldrin resistance, was detected in at least one mosquito at every study site except in Guatemala, where only the wild-type allele was found (**Figure 3A**). In Honduras, the A302S mutation was fixed at one site (HN2), where all individuals were homozygous (S/S), whilst the other two sites showed frequencies below 30% for the homozygous wild-type genotype (A/A). In Nicaragua, the homozygous wild-type genotype (A/A) reached a frequency around 93% and a single individual was heterozygous (A/S). In Panama, A302S was also fixed at one site (PA1), whilst the other two sites showed frequencies below 15% for the homozygous wild-type genotype (A/A). In contrast to the widespread distribution of A302S, V333I was only detected in the mosquitoes from Panama, demonstrating a geographically restricted pattern across Central America (**Figure 3B**). At all three sites in Panama, the homozygous mutant genotype (I/I) occurred at frequencies between 20% and 27.8%. Co-occurrence of A302S and V333I for the study sites from Panama is presented in Table 2. Of nine possible genotype combinations, six were observed. The most common genotype combination was S/S+V/I accounting with a frequency of 70%, 33.33% and 23.08% in PA1, PA2 and PA3, respectively.

**Table 2.** Co-occurrence of the *rdl* mutations A302S and V333I on the *GABA*-receptor gene of the *An. albimanus* populations from Panama. Frequency for each potential combination between the two *rdl* mutations are showed for each study site. PA1: Tortí, Panama (collected in 2023); PA2: Matusagaratí, Panama (collected in 2023); PA3: Cannán-Membrillo, Panama (collected in 2024).

| **Genotype combinations<br>A302S+V333I** | **Study sites<br>Number of individuals (frequency)** |  |  |
|  | **PA1** | **PA2** | **PA3** |
|---|---|---|---|
| **A/A+V/V** | 0 (0.00) | 1 (5.56) | 4 (15.38) |
| **A/A+V/I** | 0 (0.00) | 0 (0.00) | 0 (0.00) |
| **A/A+I/I** | 0 (0.00) | 0 (0.00) | 0 (0.00) |
| **A/S+V/V** | 0 (0.00) | 2 (11.11) | 6 (23.07) |
| **A/S+V/I** | 0 (0.00) | 1 (5.56) | 1 (3.85) |
| **A/S+I/I** | 0 (0.00) | 0 (0.00) | 0 (0.00) |
| **S/S+V/V** | 1 (10.00) | 3 (16.67) | 3 (11.54) |
| **S/S+V/I** | 7 (70.00) | 6 (33.33) | 6 (23.08) |
| **S/S+I/I** | 2 (20.00) | 5 (27.77) | 6 (23.08) |
| **Total** | 10 (100.00) | 18 (100.00) | 26 (100.00) |

A: Alanine; S: Serine; V: Valine; I: Isoleucine.

**Figure 3.**
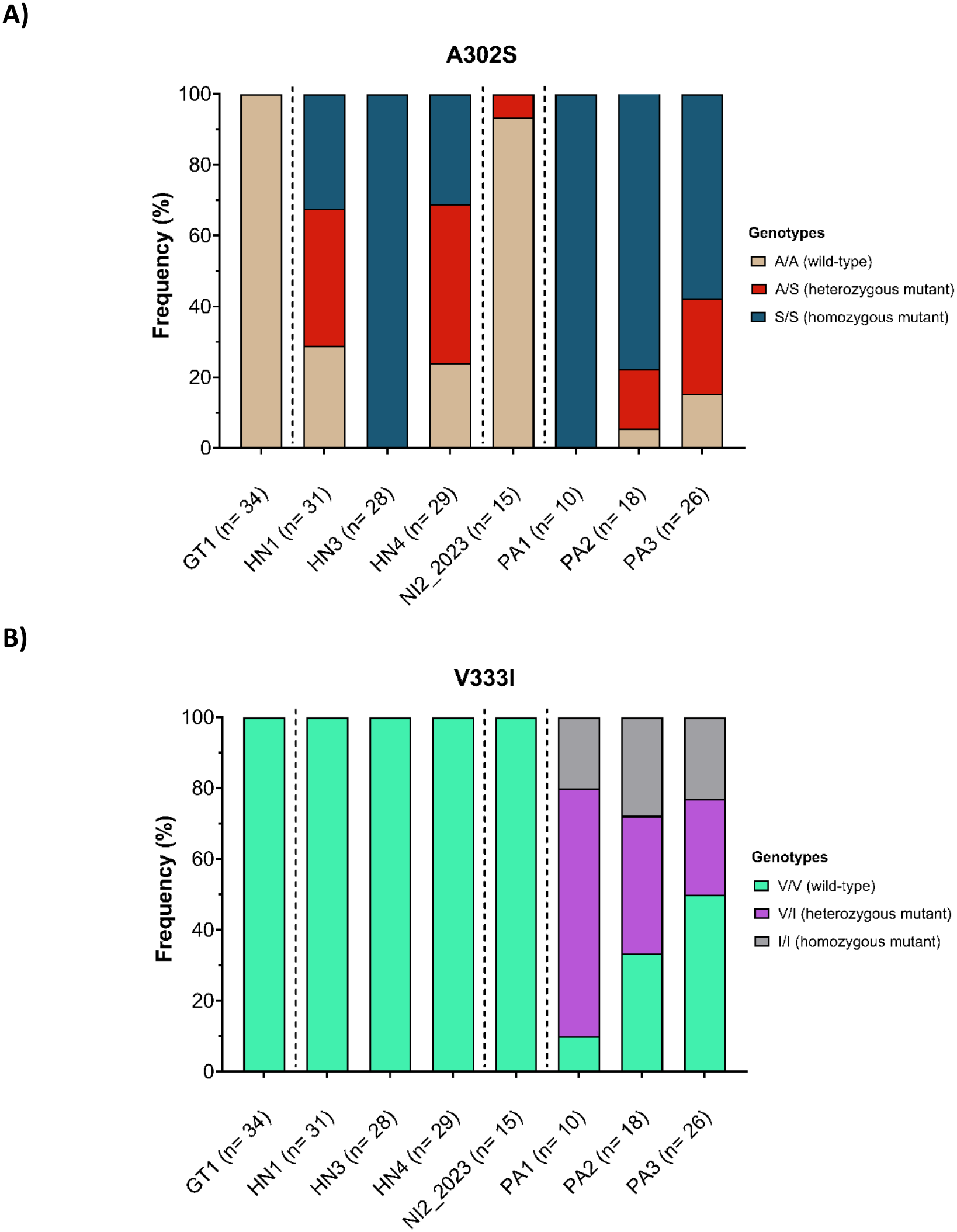
Genotype frequencies of the *rdl* mutations A302S (A) and V333I (B) in *An. albimanus* populations across Central America between 2022 and 2025. GT1: Aldea Chajmaic, Guatemala (collected in 2023); HN1: Santa Rita, Honduras (collected between 2024-2025); HN3: Comayagua, Honduras (collected between 2024-2025); HN4: Catacamas 2, Honduras (collected between 2024-2025); NI2_2023: Barrio Aleman, Nicaragua (collected in 2023); PA1: Tortí, Panama (collected in 2023); PA2: Matusagaratí, Panama (collected in 2023); PA3: Cannán-Membrillo, Panama (collected in 2024); n: Sample size; A: Alanine; S: Serine; V: Valine; I: Isoleucine.

## Discussion

Insecticide resistance is a significant threat to malaria control^59-61^. Major malaria vectors across Africa, Asia, and America have developed resistance to pyrethroids^15^, the primary insecticide class used in ITNs and indoor residual spraying (IRS); however, continuous monitoring of insecticide resistance in malaria-endemic settings is challenging because of limited funding, infrastructure and trained personnel. Furthermore, validated bioassays to assess insecticide resistance are time-consuming, require a high number of mosquitoes and must be performed under controlled environmental conditions^51,62^. The use of molecular markers to support the insecticide resistance monitoring in wild-caught mosquitoes has therefore been encouraged^63^. These markers are essential to understand the evolution and spread of resistance, as demonstrated by the *Anopheles gambiae* 1000 Genome project^64-66^. In our study, a novel TaqMan assay was used to genotype *kdr* mutations, alongside Sanger sequencing of *rdl*, in *An. albimanus* collected across Central America between 2022 and 2025. Our findings demonstrate a widespread distribution of *kdr* mutations (L995F/C) but contrasting geographic spread patterns were observed for *rdl* mutations (A302S and V333I) in *An. albimanus*. The pervasive nature of these target-site mutations underscores a complex landscape of historical and ongoing selection pressures, presenting a formidable challenge to regional malaria elimination efforts.

Phenotypic and molecular evidence of insecticide resistance in *An. albimanus* is scarce, with only sporadic reports of confirmed pyrethroid resistance in populations from the Americas^33,34,43,44,67^. Further, information about the molecular basis of insecticide resistance in *An. albimanus* is limited; however, two studies have implicated both changes in the microbiome^68^ and elevated expression of metabolic genes^44^ in pyrethroid resistance. Unfortunately, these studies did not establish molecular markers for insecticide resistance monitoring. Rather, molecular monitoring is based on known mutations in insecticide target sites, such as *kdr* mutations in the sodium channel^41,69^ and *rdl* mutations in the GABA-receptor^70,71^. Whilst there are well developed TaqMan assays for *kdr* monitoring in African populations^58^, mutations in *An. albimanus* have been reported through Sanger sequencing^40,43^, limiting the numbers of mosquitoes possible to screen. Here, a novel molecular assay was developed to detect the *kdr* mutations L995F and L995C in *An. albimanus* using TaqMan probes; this assay allows the detection of both *kdr* mutations in one mosquito by one single reaction which will help to reduce the costs to run multiple reactions and improve turnaround time for results from field collections. The accuracy observed for the novel assay (93%) was similar to other molecular assays published^72^. This new assay will be key to enhancing the pyrethroid resistance monitoring in Central America and allow regional data for deployment of the licensed pyrethroid-based interventions, especially when pyrethroids are used individually or in combination with other insecticides/synergists in the 80% (12/15 products) of the recommended formulations by the Pan American Health Organization for vector control (IRS and ITNs) in the Americas^73^.

Here we show that *kdr* mutations are widespread in *An. albimanus* from Central America with Panama and Honduras showing the highest frequencies of mosquitoes carrying these mutations. The frequencies observed in Panama, Honduras and Nicaragua in our study were higher than frequencies reported in other studies from Panama^42^ and Ecuador^43^ (*kdr* frequency lower than 50%), potentially reflecting differing insecticide selection pressures across the Americas. In contrast, frequencies in Guatemala were similar to those reported in

Ecuador^43^ and Mexico^74^ (below 10%), potentially indicating weaker insecticide selection pressure at the Guatemalan site. Furthermore, *kdr* mutations approached fixation at some study sites, as has been observed in areas of Africa with high levels of pyrethroid resistance^75-77^. Notably, the L995F mutation was the most common variant found in the *An. albimanus* populations screened despite reported fitness cost associated with this mutation^41^. In the case of L995C mutation, frequencies observed in *An. albimanus* were similar to frequencies observed in *An. sinensis*^78,79^, major malaria vector in Asia. In addition, L995C has not been reported in the *An. gambiae* species complex^65^ and no studies have yet established whether this mutation carries a fitness cost. Thus, further research is needed to determine the factors driving differences in the spatial distribution of *kdr* mutations in *An. albimanus* focusing particularly on the phenotype-genotype associations and fitness cost of individual mutations.

Sequencing of a partial fragment of the *GABA*-receptor gene spanning the *rdl* region in our samples revealed contrasting patterns of two *rdl* mutations amongst *An. albimanus* populations across Central America, potentially reflecting differing selection pressures. The first mutation, A302S, has been associated with dieldrin resistance in *An. funestus*^70^; this mutation was absent in Guatemala and at very low frequency in Nicaragua. In contrast, the frequency of the A302S mutation in mosquitoes from Honduras and Panama were similar to those previously reported in mosquitoes collected in Panama between 2021 and 2023^42^. In addition, frequencies at some study sites were similar to those observed in Africa^70,71^ and Asia^80^. The second mutation, V333I, was only found in Panama, indicating a geographically restricted distribution within our samples. The valine to isoleucine substitution at codon 333 has been reported in other *Anopheles* species^70^ but its association with insecticide resistance remains unclear. As previously reported^70^, detection of V333I at sites where A302S was also detected is consistent with previous reports suggesting that V333I occurs mainly in combination with A302S^81,82^. A third mutation, A229P, was not detected in any country screened, in contrast to a previous study from Panama^42^. The low frequency previously reported in Panama, approximately 5.5%, could explain the absence of this mutation in the other populations across Central America, although broader temporal and geographical sampling would be required to determine whether A229P is geographically restricted or has emerged recently in Panama. Notably, dieldrin has not been used for vector control since resistance was reported in *An. albimanus* between 1955 and 1960^83,84^. Nevertheless, *rdl* mutations persist at high frequency in Honduras and Panama, consistent with reports in African mosquitoes^71,85,86^. Although the use of dieldrin has long been discontinued, *rdl* resistance mutations may persist through a combination of historical selection and ongoing selective pressures. Several insecticides used in vector control, including neonicotinoids and pyrethroids, have been reported to interact with RDL as secondary target at high concentrations, potentially contributing to the maintenance of these mutations ^46^. In addition, ivermectin, which is widely used to control livestock parasites, primarily targets glutamate-gated chloride channels^87^ but can also modulate insect RDL receptors^88,89^, raising the possibility of additional selection pressure in areas where mosquitoes are exposed to treated livestock. A comparable pattern of sequential selection has been proposed in *Aedes aegypti*, in which F1534C appears to have emerged first under DDT selection, followed by additional *kdr* mutations that confer greater pyrethroid resistance when present in combination^90^. Beyond insecticide-mediated selection, a recent preprint provides evidence that *rdl* resistance mutations can confer an auditory advantage that enhances mosquito mating success, suggesting a potential fitness benefit independent of insecticide exposure^91^.

Interestingly, our results contrast with the apparent absence of canonical target-site mutations in *An. darlingi*, a major malaria vector in South America. Although resistance to DDT and pyrethroids has been reported in Colombia^92-94^, *kdr* mutations have not been detected in resistant^95^ or wild-caught mosquitoes^96^. Similarly, pyrethroid resistance was documented in *An. darlingi* populations from Brazil^97^ and French Guiana but *kdr* mutations have not been detected^96,98-100^. Recently, a multi-country study using whole-genome sequencing of 1094 *An. darlingi* across six South American countries (Colombia, Venezuela, Peru, Guyana, Brazil and French Guiana) provided further evidence supporting these earlier observations, with no canonical *kdr* mutations detected in this species^101^. The same study also confirmed the absence of the *rdl* mutation A302S in *An. darlingi*; this molecular evidence suggests that metabolic resistance may be playing the main role in the phenotypic resistance observed in *An. darlingi*, as has been proposed previously^92,102^. Nevertheless, the selection pressures driving insecticide resistance in *An. darlingi* remain unclear. Despite their differences in resistance-associated mutations, both *An. darlingi* and *An. albimanus* could be exposed to similar vector control measures^1,31^. Thus, differences in host preference, biting and resting behaviour as well as exposure to insecticides from non-public-health sources, warrant consideration when investigating the evolution of insecticide resistance in these species.

Regarding the distribution of *kdr* and *rdl* mutations in *An. albimanus*, each country showed distinct patterns potentially associated with country-specific selection pressures. In Guatemala, the municipality of Fray Bartolomé de las Casas is considered a persistent focus of residual malaria transmission and has expanding agricultural activity. A longitudinal study also reported sub-microscopic infections of malaria in pregnant women from Fray Bartolomé de las Casas^103^, highlighting the risk of undetected human reservoirs of infection. Despite efforts to eliminate malaria transmission, vector control at this study site relies solely on the use of pyrethroid-containing ITNs; however, the frequency of the *kdr* mutations was very low in the study site, aligning with the previous unpublished reports of deltamethrin susceptibility (Norma Padilla, unpublished results). Additionally, ITN coverage in the municipality of Fray Bartolome de las Casas was likely heterogenous, as ITN distribution prioritized communities with high risk of malaria transmission, meaning that not all communities received bednets. Such spatial heterogeneity in ITN coverage may maintain refuges of susceptible mosquitoes, allowing continued introduction of susceptible alleles in communities where ITNs are used. A similar mechanism has been proposed for variations in the phenotypic resistance of *An. darlingi* in French Guiana^100^. Taken together with the absence of *rdl* mutations, these results may also reflect limited overlap between mosquito breeding sites and agricultural land, as overlap with cotton or rice fields has previously been implicated in the selection for insecticide resistance^104-106^.

In Nicaragua, a marked decrease in the proportion of mosquitoes carrying L995F was observed from 2022 to 2023 in Barrio Aleman coinciding with a change in insecticide used for IRS from etofenprox (pyrethroid insecticide) to clothianidin (neonicotinoid insecticide) in the department of Puerto Cabezas^31^. The change in insecticide class was implemented in response to etofenprox and deltamethrin resistance detected by the Ministry of Health from Nicaragua. The rapid decline in 995F in *An. albimanus* may reflect reduced selection pressure from pyrethroids following the switch to clothianidin, rather than adaptation to the new insecticide class, as similar declines following relaxation of selection have been observed in other mosquitoes^107,108^. Nevertheless, deltamethrin-containing ITNs are still used in the study site Puerto Cabezas (Ministry of Health, Nicaragua). The frequency of *rdl* mutations was lower than that of *kdr*, providing no clear evidence that current pyrethroid exposure is strongly maintaining *rdl* in this population. A similar difference in the distribution of *kdr* and *rdl* mutations was reported in *An. gambiae* s.s. from The Gambia^109^. Together, the results from Nicaragua and Guatemala may suggest that the use of pyrethroid-treated ITNs alone may be insufficient to sustain *kdr* and *rdl* mutations at high frequencies in these *An. albimanus* populations. Given the limited evidence on the long-term effectiveness of insecticide resistance management strategies^110,111^, further investigation is needed to assess the impact of the mosaic application of clothianidin and deltamethrin through IRS on pyrethroid resistance in *An. albimanus* populations in Nicaragua. The observed decline in *kdr* mutation frequency following the introduction of clothianidin raises the possibility of a gradual restoration of pyrethroid susceptibility, highlighting the importance of monitoring resistance dynamics over time.

In Honduras, four different sites were screened, all of which showed high frequencies of *kdr* and *rdl* mutations in *An. albimanus*, consistent with unpublished evidence of resistance to deltamethrin and permethrin in these mosquito populations (Denis Escobar, unpublished results). Entomological studies have shown that malaria-endemic regions in Honduras differ in the mosquito species composition^112^ and feeding behavior^113^. High genetic diversity and thus gene flow have also been reported in the *An. albimanus* populations from Honduras^10^, consistent with the detection of both resistance markers across multiple sites, rather than their restriction to individual sites. Although pyrethroid-containing ITNs are the cornerstone of vector control in Honduras, malaria transmission risk and potential non-public-health sources of insecticide exposure differ among the study sites. So far in 2026, *P. vivax* accounts for 13 confirmed-malaria cases in Olancho department and two cases in Yoro department. Additionally, an imported case of *P. falciparum* from Africa was reported in Comayagua department^114^. In contrast with the study sites from Guatemala and Nicaragua, agricultural activity is intense in Comayagua, whereas livestock farming is common in Catacamas, Olancho and Santa Rita, Yoro^115^, which may exposed mosquito populations continuously to other insecticides. Although mosquitoes were not collected in specific localities with active transmission, together, the target-site mutations data reflects the complexity of the receptivity and spatial heterogeneity on those areas and across the country, and should be taken in count in order to prevent re-establishment or accelerate elimination.

In Panama, the frequencies of *kdr* and *rdl* mutations in the three study sites were consistent with a recent report based on mosquitoes collected before 2024 in the indigenous comarcas of the Darien region^42^. Of the two sites screened, Matusagaratí and Canaán-Membrillo are also located in the Darien region, but are not part of the indigenous comarcas. Indigenous regions account for approximately 90% of the total malaria cases in Panama and historical use of organophosphates, pyrethroids and, more recently, neonicotinoids has been reported^42,84^. Potential sources of insecticide selection pressure at Matusagaratí, Tortí and Cannán-Membrillo include insecticides applied to livestock, intensive rice cultivation, and interventions using pyrethroid-treated ITN/thermal fogging, respectively. Phenotypic resistance to pyrethroids has been reported at other sites in Panama^34^ but has not been assessed in our study sites. The high *kdr* and *rdl* frequencies indicate the potential for target-site-mediated resistance in these populations, but phenotypic bioassays are required for confirmation. Together, the results from Honduras and Panama may suggest that the use of pyrethroid-treated ITNs in combination with non-public-health sources of insecticide exposure may be sustaining *kdr* and *rdl* mutations at high frequencies in these *An. albimanus* populations.

An important limitation of our study is the availability of mosquito samples, which constrained the number of individuals analysed per site and the geographical coverage within each country. Furthermore, the cross-sectional nature of the collections provides a snapshot of the geographical distribution of *kdr* and *rdl* mutations, but does not capture their temporal dynamics. We were also unable to systematically characterise agricultural practices, livestock production and associated insecticide use at each study site, precluding quantitative assessment of their contribution to resistance-associated allele frequencies. Nevertheless, we hypothesize that variation in land use and associated insecticide exposure, together with differences in vector control interventions, may contribute to the geographical patterns of *kdr* and *rdl* frequencies observed in *An. albimanus* across Central America. Future studies should combine standardised phenotypic bioassays with longitudinal molecular surveillance to establish whether the target-site mutation frequencies observed here correspond to phenotypic resistance and to monitor changes in resistance over time. In particular, investigating the influence of ITN coverage and use, changes in IRS insecticides, and agricultural and livestock insecticide exposure will help to clarify the selective pressures shaping these patterns. Finally, the present screening was restricted to the L995F and L995C *kdr* mutations and a partial region of the GABA receptor gene containing known *rdl* mutations. Broader molecular screening, including whole-genome sequencing, will be valuable for identifying additional target-site mutations and characterising other potential resistance mechanisms in *An. albimanus*.

## Conclusion

This study presents the first regional molecular screening of target-site mutations associated with insecticide resistance for *An*. albimanus across Central America in the context of malaria elimination. *Kdr* mutations were detected in every country screened, whereas *rdl* mutations were detected in Honduras, Nicaragua and Panama but were absent from Guatemala. Their marked spatial and temporal variation indicates distinct local resistance profiles and potentially different histories of insecticide selection. The co-existence of *kdr* and *rdl* mutations in *An. albimanus* highlighted the current threat of insecticide resistance for the ongoing and future insecticide-based interventions. Importantly, we developed and applied a novel TaqMan assay that simultaneously genotypes the L995F and L995C *kdr* mutations in a single reaction. By reducing the number of reactions required, this assay provides a rapid and potentially cost-effective tool for routine molecular surveillance of *An. albimanus* populations across Central America. The high *kdr* and *rdl* frequencies detected in Honduras and Panama identify priority populations for phenotypic testing and evaluation of current insecticide-based vector control. Integrating this assay with phenotypic bioassays, intervention and insecticide-use data, and whole-genome sequencing will be essential to monitor changes in resistance, identify additional mechanisms and distinguish local emergence from regional spread. Such surveillance will support evidence-based resistance management and help preserve the effectiveness of vector control during ongoing malaria-elimination efforts.

## Supporting information

SuppTable1

## Acknowledgements

We thank Carlota Garcia for her assistance with molecular assays and Jose G Juarez for the development of the collection sites map. We are highly grateful to José R Rovira and Ronald Peña (INDICASAT AIP) for their expert support in mosquito sampling, rearing, and taxonomy in the Darien province of Panama. We especially thank our collaborators of the Vector Control Programs from Central America for their assistance during the mosquito collections.

## Funding

This study was funded by a prize of the Manfred Lautenschläger Foundation awarded to VAI, and JCL was funded by a DAAD fellowship (91828456). DE and field work in Honduras was funded by Genetic Research Center, CIG-UNAH. JRL is supported by the National Research System (SNI) of the National Secretariat for Science, Technology, and Innovation (SENACYT) from Panama under grant number SNI 002-2026.

## Author contributions

JCL performed mosquito collections, DNA extractions, primers and probes design, molecular screening, data analysis and drafted the first draft of manuscript. JSR performed DNA extractions and molecular screening. LM performed the optimization and validation of the novel TaqMan assay. DE, DS, JRL, SO, MMJ, WKP and NP facilitated mosquito and DNA samples, assisted with the interpretation of results at country level and contributed to the manuscript. VAI conceived and guided the study, participated in the interpretation of results, and contributed to the drafting of the manuscript. All authors read and approved the final manuscript.

## Data availability

All data generated or analysed during this study are included in this published article.

## Additional information

### Consent for publication

All authors reviewed and approved the manuscript before it was submitted for publication.

### Competing interests

The authors declare no competing interests.

### Ethical approval

No ethics approval was required to conduct the mosquito collections since this study did not involve human participants and mosquito collections were carried out as part of the entomological surveillance of the public health system from each country.

## Notes

### Competing Interest Statement

The authors have declared no competing interest.

