## Supplementary material for "Molecular signatures of insecticide resistance in *Anopheles albimanus* populations across Central America, a target for malaria elimination": SuppTable1


**Supplementary Table 1. Insecticide resistance status and GPS coordinates of the mosquito collection sites across Central America for *An. albimanus*.**

| Country | Year | Site | ID | Coordinates | IR status |
| --- | --- | --- | --- | --- | --- |
| **Guatemala** | 2023 | Aldea Chajmaic, Fray Bartolomé de las Casas | GT1 | 15.732593, -89.857349 | S |
| **Honduras** | 2024-2025 | Santa Rita, Yoro | HN1 | 15.214271, -87.732759 | R-D/P |
| | | Catacamas 1, Olancho | HN2 | 14.847065, -85.869008 | R-D/P |
| | | Comayagua, Comayagua | HN3 | 14.439279, -87.689953 | R-D/P |
| | | Catacamas 2, Olancho | HN4 | 14.829033, -85.841231 | R-D/P |
| **Nicaragua** | 2022 | Barrio Aleman, Puerto Cabezas | NI1_2022 | 14.026017, -83.398222 | R-D |
| | 2023 | Barrio Aleman, Puerto Cabezas | NI2_2023 | | SR-D |
| **Panama** | 2023 | Torti, Panama Este | PA1 | 8.908913, -78.392294 | U |
| | | Matusagaratí, Darien | PA2 | 8.317694, -77.912000 | U |
| | 2024 | Canaán-Membrillo, Darien | PA3 | 8.634722, -77.805333 | U |

IR: insecticide resistance; S: susceptible to pyrethroids; R: resistant; SR: suspected resistance; D: deltamethrin; P: permethrin; U: unknown.
